# Immunomodulatory effects of single legacy PFAS and their real-life mixture: integrating epidemiological and high-dimensional cytometry evidence into hazard assessment

**DOI:** 10.64898/2026.12.10.772993

**Authors:** Sergio Gómez-Olarte, Allison C. Spring, Arkadiusz Pierzchalski, Julia Howanski, Nicole Meyer, Ana C. Zenclussen, Anne Schumacher

**Author notes:** Corresponding author: Department of Environmental Immunology, Helmholtz Centre for Environmental Research – UFZ, Permoserstraße 15, 04318 Leipzig, Germany.

## Abstract

Although human populations are exposed to mixtures of per- and polyfluoroalkyl substances (PFAS), most experimental studies test single compounds above blood concentrations. Therefore, the main cellular targets and direct immunomodulatory effects of PFAS mixtures remain poorly understood. We aim to assess associations between serum PFAS and circulating leukocytes in adults, and to investigate whether a PFAS mixture at human blood concentrations (HBC) and its components modulate lymphocyte phenotype and function. Six PFAS (PFOS, PFOA, PFHxS, PFNA, PFDA, and PFUnDA) were scaled to the reference HBC (1-fold) and correlated with white blood cells (WBC) in 2,070 adults across six NHANES cycles (2007-2018) using survey-weighted regression and quantile g-computation. Human PBMCs, anti-CD3/CD28-stimulated CD4 T cells, and enriched B cells (n=6-7) were exposed for 24 h or eight days to the same six PFAS and their mixture (MIX) at 1- to 1000-fold HBC or 0.1% DMSO. Cells were immunophenotyped using mass and flow cytometry with high-dimensional clustering, and protein secretion was quantified by bead-based immunoassays. In NHANES, doubling concentrations of PFDA and PFUnDA were associated with lower WBC counts and, together with PFOS, increased lymphocyte percentages. A one-quartile increase in the mixture was associated with reduced WBC counts by 2.4% (95% CI: −4.46, −0.37). *In vitro*, the MIX did not alter PBMC composition or viability but increased Tcm CD4 and memory B cells at 100- and 1000-fold HBC, respectively. Within stimulated CD4 T cells, the MIX reduced CD69+ CD25+ cells across naive, memory, and Th-like subsets, with PFOS reproducing most of these effects. For the T cell activation endpoint, the MIX effect was smaller than the sum of its components at 100-fold HBC. Conversely, TNF-α+ Tem cells increased following exposure to the MIX and single PFAS ranging from 1- to 100-fold HBC. In enriched B cells, PFUnDA at 1-fold HBC reduced IFN-γ, TNF-β, and IgG4 secretion without affecting cell proliferation or viability. PFAS exposure was associated with altered circulating leukocyte profiles and lymphocyte activation and secretory function *in vitro*. These findings support assessing both individual PFAS and their mixtures across human-relevant exposure ranges.

## Introduction

Per- and polyfluoroalkyl substances (PFAS) are synthetic chemicals used to produce firefighting foams, outdoor clothing, and coated cookware because of their heat resistance and water-repellent properties (1). PFAS are extremely persistent in environmental matrices, including water, soil, and air (2), and can be detected in the blood of virtually the entire general population (3). Long-chain PFAS, namely perfluorooctane sulfonate (PFOS) and perfluorohexane sulfonate (PFHxS), have half-lives of several years in humans as they bioaccumulate in organs like the liver (4, 5). Although chronic human exposure to single legacy PFAS, including PFOS, PFHxS, perfluorooctanoic acid (PFOA), perfluorononanoic acid (PFNA), perfluorodecanoic acid (PFDA), and perfluoroundecanoic acid (PFUnDA), has been associated with reproductive issues, carcinogenesis, neurotoxicity, metabolic diseases, and immunotoxic effects (6, 7), the evidence on their mixture effects is still incomplete. Potential additive effects are especially concerning for public health, as chemicals below their no-observed-adverse-effect levels may still display immunotoxic effects within a mixture (8). For instance, we recently showed that a mixture containing short- and long-chain PFAS reduced the activation of human T cells and basophils more strongly than the corresponding single compounds tested at the same nominal concentrations (9).

Immunotoxicity is considered one of the most sensitive adverse effects attributed to PFAS (10). Epidemiological studies have shown a consistent association between PFAS exposure and reduced antibody responses to vaccination, including tetanus, diphtheria, rubella, and influenza, in children and adults (11–13). Disruption of humoral immunity was critical for the European Food Safety Authority’s definition of tolerable weekly intake (4.4 ng/kg body weight), which covers the sum of PFOS, PFOA, PFHxS, and PFNA (14). Mouse studies have confirmed that PFOS, PFOA, PFHxS, and PFDA can reduce the titers of surface antigens of sheep red blood cells (SRBC)-specific IgM at doses ranging from 0.05 to 5 mg/kg (15–18). *In vitro*, PFOA and PFOS at low concentrations (1.26-2.5 ng/mL) also suppressed IgG- and IgM-T-cell-dependent production within the peripheral blood mononuclear cells (PBMC) pool, whereas PFHxS reduced IgM levels only at 10 µg/mL in male donors (19, 20). Therefore, the current regulation of PFAS exposure in food is based on this endpoint, whereas the underlying cellular processes involved in antibody responses, including the potential direct modulation of T cells and antibody-independent secretory function of B cells, remain underexplored. In line with this hypothesis, PFHxS suppressed Th2 cytokines in mice with decreased antigen-specific IgM, and PFOA altered T cell numbers while reducing MHC-II expression on B and dendritic cells (DCs) (16, 21), suggesting T helper (Th) cells are a plausible PFAS target.

As highlighted by the EU-funded ENDOMIX project, this knowledge gap stems from testing PFAS under the chemical-by-chemical approach, while neglecting potential PFAS mixture effects in real-life exposure scenarios (22, 23). Since *in vitro* studies are rarely interpreted on the exposure scale as the epidemiological associations they aim to explain, it remains unclear whether the reported PFAS immunotoxic effects described in cell models occur at concentrations measured in the general population. To address this question, our group has tested *in vitro* a PFAS mixture designed according to the relative human blood concentration (HBC) of persistent organic pollutants measured in Scandinavian populations (24). At 1000-fold HBC, the mixture modulated the PBMC response to the SARS-CoV-2 spike peptide by reducing the B cell compartment and chemokine secretion, while increasing IFN-γ production in T and NK cells (25). Furthermore, it selectively reduced circulating T follicular helper (Tfh)-like 17 cells, plasmablasts, and spike-specific IgG secretion (26). However, these findings mostly captured the effects of the whole PFAS mixture at concentrations several-fold higher than HBC and were limited to antigen-specific responses within the PBMC pool. Therefore, many questions remain unanswered, including which PFAS component drives the observed effects, whether lymphocytes are targeted directly rather than through modulation of antigen-presenting cells (APCs), whether the mixture behaves as the sum of its components, and how immunophenotypic changes translate to PFAS exposure in the general population.

In the present study, we integrated epidemiological data with mechanistic *in vitro* bioassays to characterize the immunomodulatory effects of PFAS at realistic exposure doses. First, we examined whether individual serum PFAS and their mixture are associated with circulating leukocyte subsets in adults from the US National Health and Nutrition Examination Survey (NHANES). We then investigated the effects of the PFAS mixture and its individual components on unstimulated PBMCs, TCR-stimulated CD4 T cells, and enriched B cell cultures across a concentration range corresponding to 0.5- to 1000-fold HBC. Using high-dimensional single-cell phenotyping and multiplexed quantification of secreted cytokines and immunoglobulins (Ig), we characterized changes in immune cell composition and functionality and explored whether the PFAS mixture effects differed from the sum of its individual components. Together, these approaches allowed us to identify direct cellular targets of six legacy PFAS and assess the contribution of additive effects to PFAS-induced T cell modulation at concentrations including general-population exposure.

## Materials and Methods

### NHANES study design

Associations between serum PFAS and circulating leukocytes were assessed using data from the US NHANES, which is a continuous survey conducted in two-year cycles by CDC’s National Center for Health Statistics (NCHS) using a complex, multistage probability sampling design. The NCHS Research Ethics Review Board approved all NHANES protocols, and all participants gave written informed consent. We used data from six consecutive cycles (2007-2008 to 2017-2018) with serum PFAS measurements at random, representing one-third of the subsample of participants over 12 years (27). The present analysis included adults aged 25 to 45 years with serum PFAS measurements, white blood cell (WBC) counts, and complete sociodemographic and lifestyle information (**Table S1**). The exclusion criteria were pregnancy, reporting current use of a systemic or topical corticosteroid, missing WBC counts or having values outside a plausible range (2.5-15.0 x 10^3^ cells/µL), having a glomerular filtration rate below 60 mL/min/1.73 m^2^ (28) or failing kidneys, any liver condition, cancer, rheumatoid or psoriatic arthritis or thyroid disease, gastrointestinal illness, influenza, and pneumonia or ear infection in the preceding 30 days (**Figure S1A**).

### Definition of exposures, outcomes, and covariates

PFOS, PFOA, PFHxS, PFNA, PFDA, and PFUnDA were quantified by online solid-phase extraction coupled to high-performance liquid chromatography and tandem mass spectrometry (29). Concentrations below the limit of detection (LOD) were imputed with LOD/√2 by NHANES (**Table S2**). From 2013-2014 onwards, total PFOS and total PFOA were calculated as the sum of their linear and branched isomers. Complete blood counts with a five-part leukocyte differential were performed in the mobile examination center with a Beckman Coulter hematology analyzer. Outcomes comprised WBC, lymphocyte, and monocyte counts, as well as lymphocyte and monocyte percentages of the WBC counts (**Table S3**). The following covariates were selected a priori as potential confounders (**Figure S1B**): age, sex, race and ethnicity, family income-to-poverty ratio, serum cotinine as a marker of tobacco smoke exposure, body mass index (BMI), and survey cycle (30, 31). The cycle accounts for differential temporal trends in PFAS concentrations (3) and changes in laboratory methods (**Table S2**).

### Statistical analysis of NHANES data

PFAS concentrations were scaled to 1-fold (x) HBC values detected in Scandinavian populations (**Table 1**) and log2-transformed; thus, effect estimates are expressed per doubling of reference concentrations tested in the *in vitro* immunoassays. All regression analyses accounted for the complex survey design. Statistical variance was estimated by Taylor series linearization using strata and primary sampling units (PSUs) (32). Multicollinearity between PFAS compounds was assessed by pairwise Spearman rank correlation. Associations between single PFAS and outcomes were estimated with separate survey-weighted linear regression models adjusted for covariates, and reported as the percentage change and 95% confidence intervals (CIs). The joint mixture effect and weights (positive and negative) representing each chemical’s relative contribution to the overall effect were estimated by quantile g-computation (33). As this framework does not account for strata and PSUs, the same quartile scores were fitted on the full survey design restricted to the analytic sample, and the mixture effect was defined as the sum of the six quantized exposure coefficients. Joint estimates were back-transformed and are reported as the percentage change per one-quartile increase in all six PFAS. In a sensitivity analysis, a linearization-independent variance estimate was computed with a bootstrap resampling of whole PSUs (1,000 iterations, **Table S4**).

**Table 1.** Nominal concentrations of tested single legacy PFAS and their relative levels (folds) to human blood concentration (HBC) in the reference Scandinavian population.

| **[ng/mL]** | **PFOS** | **PFHxS** | **PFOA** | **PFNA** | **PFDA** | **PFUnDA** | **Sum** | **Exposure category** | **Reference concentrations** |
|---|---|---|---|---|---|---|---|---|---|
| 0.5-fold HBC | 11.174 | 1.711 | 0.872 | 0.254 | 0.097 | 0.095 | 14.2 | General population, present day | 11.8 ng/mL PFOS (GM, NHANES 2007-2008) to 3.6-4.3 ng/mL (GM, NHANES 2017-2018); present-day P95 sum ~10-18 ng/mL in human serum (3) |
| 1-fold HBC | 22.348 | 3.422 | 1.743 | 0.507 | 0.193 | 0.190 | 28.4 | General population, 2000s and present-day upper percentiles | 28.4 ng/mL total PFAS in 2000s Scandinavian human blood (24); ~4× the 6.9 ng/mL EFSA TWI equivalent for Σ4 PFAS in human serum (69) |
| 10-fold HBC | 223.48 | 34.22 | 17.43 | 5.07 | 1.93 | 1.90 | 284 | Highly exposed communities and occupational exposure | 135 ng/mL PFOS + 114 ng/mL PFHxS (GM, AFFF-exposed community serum) (70); 190 ng/mL PFOA (P95, Veneto serum) (71); 192 ng/mL PFOS (P95, European workers' serum) (72) |
| 100-fold HBC | 2,234.8 | 342.2 | 174.3 | 50.7 | 19.3 | 19.0 | 2,840 | Upper range of fluorochemical occupational exposure | 1,000-5,100 ng/mL PFOS/PFOA reported in retired and active fluorochemical manufacturing workers' human serum (46, 67) |
| 500 to 1000-fold HBC | 11,174-22,348 | 1,711-3,422 | 871.5-1,743 | 253.5-507 | 96.5-193 | 95.0-190 | 14,201-28,403 | Environmental point-source | Exceeds documented human blood levels; within mg/L scale (up to ~15-28 mg/L) measured in AFFF source-zone groundwater (47) |

The 1-fold HBC values reflect general-population blood levels in Scandinavia at the time the MIX was designed (2000s), and the sum of PFOS, PFOA, PFHxS, and PFNA at 1-fold HBC (28.0 ng/mL) corresponds to approximately four times the serum level equivalent to the current EFSA TWI. AFFF: aqueous film-forming foam; EFSA: European Food Safety Authority; GM: geometric mean; NHANES: National Health and Nutrition Examination Survey; P95: 95th percentile; TWI: tolerable weekly intake; Σ4 PFAS: sum of PFOA, PFOS, PFHxS, and PFNA.

### PFAS in vitro exposure and tested concentrations

The six tested PFAS and their real-life mixture, referred to as MIX onwards, were designed and prepared at the Norwegian Institute of Public Health based on biomonitoring data from Scandinavian populations (24) (**Figure 1A**, **Table 1**). Suppliers, purities and CAS numbers are provided in **Table S5**. Working stocks were prepared in dimethyl sulfoxide (DMSO) at 1,000-fold the final concentrations, stored at −80 °C as single-use aliquots, and thawed before being diluted in culture medium. PFAS exposure concentrations are expressed as fold HBC and compared against the solvent control at a final concentration of 0.1% DMSO. Human PBMCs and CD4 T cells were exposed to the MIX at 1-, 100-, and 1000-fold HBC, while the isolated CD4 T cells were also exposed to single PFAS at the concentrations reached within the MIX. B cells were exposed to single PFAS and their MIX at 0.5-, 1-, 10-, 100-, 500-, and 1000-fold HBC. The tested PFAS ranges were chosen because they are human- and environmentally relevant (**Table 1**).

**Figure 1.**
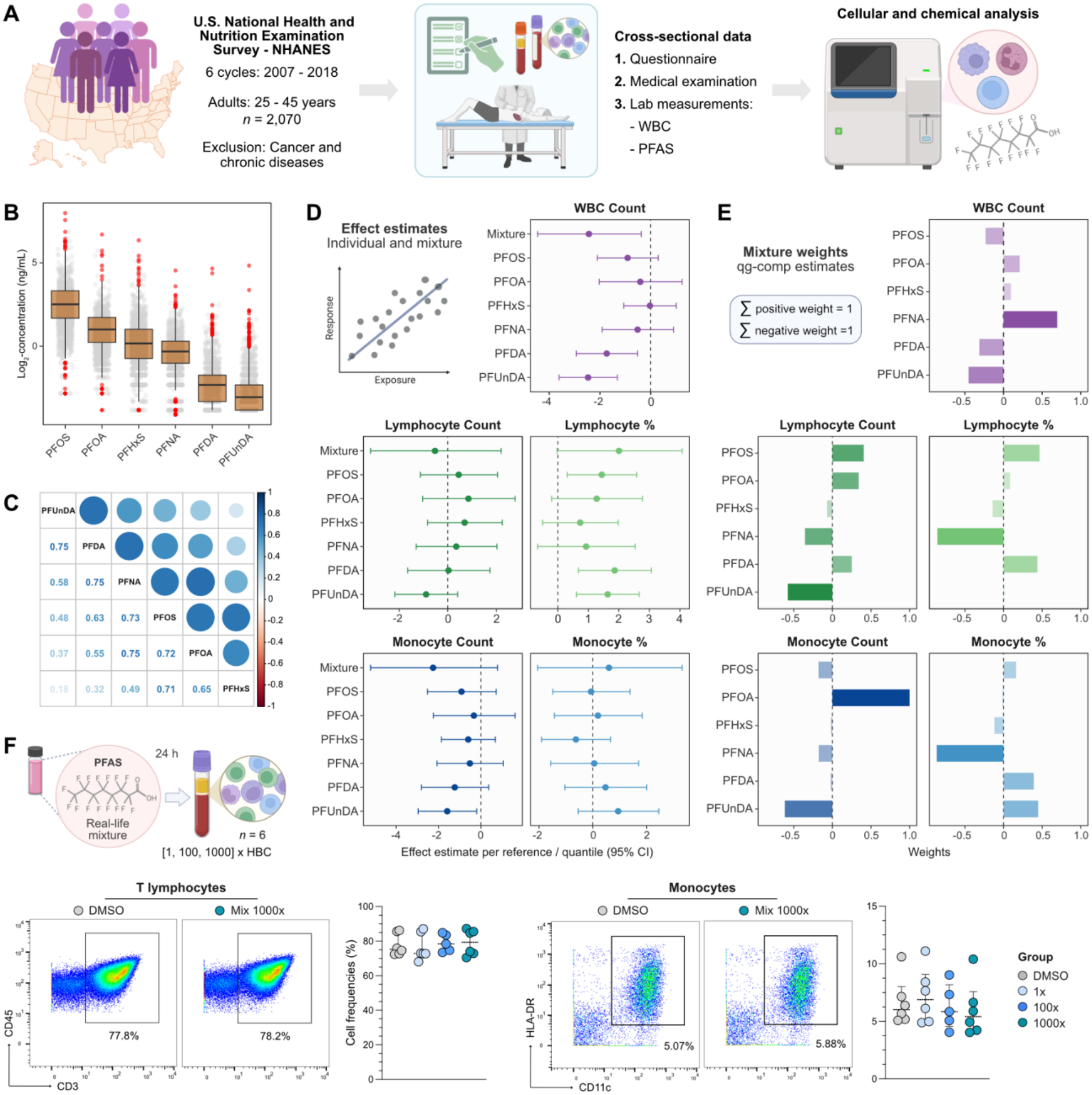
Serum PFAS are associated with circulating leukocytes in US adults. (**A**) Design of cross-sectional analysis in 2,070 NHANES participants (2007-2018). (**B**) Distribution of serum PFAS concentrations in ng/mL (log2-transformed). (**C**) Spearman rank correlation matrix of the log2-transformed serum PFAS concentrations. (**D**) Percentage change (95% CI) in counts and frequencies of white blood cells (WBC), lymphocytes, and monocytes per doubling of each PFAS concentration (single-pollutant models) and per one-quartile increase in all six PFAS. Survey-weighted models were adjusted for age, sex, race and ethnicity, family income-to-poverty ratio, serum cotinine, body mass index, and survey cycle. (**E**) Positive and negative weights of each PFAS in the quantile g-computation models. (**F**) Representative flow cytometry plots and frequencies of CD45+ CD3+ T lymphocytes and HLA-DR+ CD11c+ monocytes from resting PBMCs (n = 6) exposed to the PFAS MIX at 1-, 100-, or 1000-fold HBC for 24 h. Each concentration was compared with DMSO using paired ANOVA followed by Dunnett’s test.

### Human blood donors and PBMC isolation

Peripheral blood samples were obtained from eight healthy adults, 4 males and 4 females, aged 26 to 39 years (median 32), who were non-smokers and had no chronic disease. The study was approved by the ethics board of the University of Magdeburg (No. 179/18), and written informed consent was obtained from all participants. PBMCs were isolated from 20 mL of blood collected in BD Vacutainer tubes with EDTA (Cat # 367526, Berkshire, UK) using Ficoll-Paque Plus (17-1440-02, GE Healthcare, Chicago, IL, USA) according to the manufacturer’s instructions. Washed PBMCs were diluted 1:4 in Türk’s solution (HX778468, Merck KGaA, Darmstadt, Germany) and counted using a Neubauer chamber (8110103, Hirschmann Laborgeräte, Eberstadt, Germany). Cells were cryopreserved in medium with 10% DMSO (A36720100, AppliChem, Darmstadt, Germany) and 90% fetal bovine serum (FBS, P30-3031, PAN Biotech, Aidenbach, Germany) at a density of 10×10^6^ cells per vial. All cryovials were stored in liquid nitrogen until use. PBMCs from six donors were used for CyTOF analysis, while CD4 T cells and B cells were enriched from the PBMCs of seven donors.

### PBMC immunophenotyping by mass cytometry (CyTOF)

PBMCs were thawed and seeded overnight (1.0 x 10^6^ cells per well) in complete RPMI-1640 medium (21875-091, Gibco, Paisley, UK) containing 10% FBS, 1% penicillin–streptomycin (1670249, MP Biomedicals, Ohio, US), 10 mmol/L HEPES (15630–080), 1 mmol/L sodium pyruvate (11360–039), and 100 nmol/L MEM non-essential amino acids (11140-050, Gibco, Grand Island, US), using U-bottom ultra-low attachment 96-well plates (12-456-721, Corning, Kennebunk, ME, USA). The MIX or 0.1% DMSO was then added for 24 h at 37°C and 5% CO_2_ to the resting cells (steady state). Cells were stained with the Maxpar Direct Immune Profiling Assay (201325, Standard BioTools, Boston, MA, US) following the manufacturer’s protocol with minor modifications (**Table S6**). Four wells per donor and condition were pooled before the acquisition of 500,000 events per sample on a Helios mass cytometer (Standard BioTools). One sample (donor D02 at 100-fold HBC) was lost during acquisition.

### CD4 T cell isolation and TCR-dependent stimulation

CD4 T cells were isolated from the PBMCs of seven donors by magnetic activated cell sorting (MACS) using the MojoSort Human CD4 T Cell Isolation Kit (480010, BioLegend, San Diego, CA, USA). Between 1.0-1.5×10^5^ cells were seeded in complete RPMI-1640 medium using U-bottom 96-well plates (163320, Thermo Fisher Scientific, Waltham, US) and stimulated with 5 µg/mL anti-CD3 (coated) and 1 µg/mL soluble anti-CD28 (clones: OKT3 and CD28.2; BioLegend) in the presence of each single PFAS, the MIX, or 0.1% DMSO for 24 h at 37°C and 5% CO_2_. In the last 4 h of stimulation, 3 µg/mL brefeldin A (00-4506-51eBioscience, San Diego, CA, USA) was added to block protein secretion. To validate the activation panel, cells were also cultured in medium alone or with 2.5 µg/mL of phytohaemagglutinin (PHA-L; SAE0214, Sigma-Aldrich, St. Louis, MO, US) as negative and positive controls for TCR-dependent activation, respectively (**Figure S8**). Exposed cells were stained with an 18-color spectral flow cytometry panel previously developed in our department (34) (**Table S7**), which includes the viability marker Zombie NIR (1:4000 in PBS, BioLegend). Briefly, surface staining was performed in PBS with 1% FBS for 30 min at room temperature (RT). Cells were washed, fixed, and permeabilized with the eBioscience Foxp3 Transcription Factor Staining Buffer Set (00-5523-00) following the manufacturer’s instructions, and then intracellularly stained for 30 min at RT. At least 40,000 events per sample were acquired and unmixed on a CYTEK Aurora 5 Laser device (CYTEK Biosciences, Fremont, CA, USA).

Manual gating in FlowJo v10.0 was used to validate the clustering results (**Figures S2 and S7**). For immunophenotyping, CD4 T cells were classified as naive (CD45RA+ CD62L+), central memory (Tcm, CD45RA- CD62L+), effector memory (Tem, CD45RA- CD62L-) and terminally differentiated effector memory (Temra, CD45RA+ CD62L- CD27-) cells. Th subsets were identified as Tfh-like (CXCR5+) and Th1-, Th1/Th17-, Th2-, Th17- and Th22-like cells based on CXCR3, CCR4, CCR6 and CCR10. Regulatory T cells (Tregs) were gated within CD25+ FoxP3+ cells. Activation was determined by co-expression of CD69 and CD25 or expression of CD40L (CD154), and effector function by expression of TNF-α and IFN-γ (34). Activated metaclusters with more than 50 cells per sample were compared individually against the DMSO control (**Table S14**).

### B cell enrichment and protein production quantification

Human B cells were enriched by MACS (130-101-638, Miltenyi Biotec, Bergisch Gladbach, Germany) and seeded at 3.0 x 10^4^ cells per well in ImmunoCult-XF B Cell Base Medium with 2% ImmunoCult-ACF Human B Cell Expansion Supplement (100-0645, STEMCELL Technologies, Vancouver, Canada) and 1% penicillin–streptomycin (L0018, Biowest, Nuaillé, France). Cells were exposed in duplicate to single PFAS, their MIX, or 0.1% DMSO for 8 days at 37°C and 5% CO_2_; the medium and PFAS compounds were renewed on day five. Supernatants were then collected and frozen at −80°C, and the cells were analyzed by flow cytometry. Enriched B cells were stained with the eFluor506 fixable viability dye 1:200 in PBS with 1% FBS and intracellularly with the Alexa Fluor 647-conjugated anti-Ki-67 (1:200 in saponin, clone Ki-67) after fixation and permeabilization (30 min at RT) as previously described (35). Approximately 20,000 events per sample were acquired on an Attune NxT Flow Cytometer (Thermofisher Scientific). B cell-related activation and survival factors, cytokines, and IgGs were quantified (pg/mL) in culture supernatants using the LEGENDplex Human Immunoglobulin Isotyping Panel kit and LEGENDplex Human B Cell Panel kit (740637/740526, BioLegend) according to the manufacturer´s instructions. The generated data were analysed using the LEGENDplex™ Data Analysis Software Suite.

### High-dimensional and manual cytometry data analysis

Events were extracted from FCS files using FlowJo v10 (BD Biosciences). For CyTOF data, live, single CD45+ cells (**Figure S2**) and 10,000 events per sample were exported with all uncompensated parameters. For the spectral data, live CD4 T cells were pre-gated (**Figure S7**), and 20,000 events per sample were exported with all compensated parameters. Non-informative channels were removed. Intensities were transformed with the inverse hyperbolic sine function (CyTOF) or automatic logicle transformation (spectral data). Principal components were used as input for uniform manifold approximation and projection (UMAP) (36) and t-distributed stochastic neighbor embedding (t-SNE) (37). The clustering was conducted in two steps: First, we applied PhenoGraph to infer the number of communities from a k-nearest-neighbor graph on 1,000 events per sample, and then FlowSOM (38) to consolidate the structure on 8,000-10,000 events per sample. The 22 PBMC metaclusters were annotated from their median marker expression using predefined phenotype definitions (**Tables S8-S10**). Metaclusters co-expressing markers of mutually exclusive lineages or lacking lineage signal were labelled as doublets or unassigned and excluded. CD4 T cells from all PFAS conditions and DMSO were clustered together into 17 metaclusters and annotated using individual marker thresholds placed at gaps in the distribution of the metacluster medians (**Tables S11-S13**). High-dimensional cytometry (HDC) analyses were performed with the R package cyCONDOR (39).

### Statistical analysis of in vitro data

All endpoints, including cell and metacluster frequencies, mean expression values, and relative secreted protein concentrations, were analyzed by paired ANOVA followed by Dunnett’s test against the DMSO control. Secreted protein concentrations were log2-transformed and expressed as the log2 fold change relative to DMSO. The PHA and medium controls were compared by paired t-tests. Given the exploratory study design, *p*-values were not corrected for multiple testing across cell populations, endpoints, and PFAS treatments. Thus, isolated findings with *p*-values near 0.05 are reported as hypothesis-generating and are not interpreted as individual effects. Nonetheless, Dunnett’s test adjusted *p*-values across all concentrations for each endpoint. Statistical significance was defined using a *p* < 0.05. To assess whether the mixture effect on CD4 T cell activation (measured) corresponded to the sum of individual PFAS effects (expected under additivity), differences in CD69+CD25+ cell percentages relative to DMSO were compared using paired t-tests. All statistical analyses were conducted using R (v4.4.0) (40).

### Pathway enrichment analysis

To interpret enriched B cell secreted proteins at the pathway level, a pre-ranked gene set enrichment analysis was performed against the Kyoto Encyclopedia of Genes and Genomes (KEGG) database (41) with clusterProfiler (42). Each of the 19 measured proteins was mapped to one coding gene. Genes were then ranked by the t-statistic from the comparison of single PFAS and their MIX at 1000-fold HBC vs. DMSO. To avoid inflated enrichment scores, the universe was restricted to the measured proteins without background padding, and only pathways containing 3 to 15 measured proteins were tested. Pathways with a false discovery rate (FDR) < 0.15 after Benjamini-Hochberg adjustment were considered enriched. Pathways containing an identical set of measured proteins were collapsed to one representative term (**Table S15**).

## Results

### Serum PFAS concentrations are associated with circulating leukocytes in US adults

We first assessed whether PFAS exposure in the US general population was correlated with circulating leukocytes. The sample included 2,070 NHANES participants (2007–2018) aged 25-45 years without cancer, chronic inflammatory diseases, or active infections (**Figure 1A**). Most participants were non-Hispanic white (59.7%) and male (54.5%), with high income (41.8%) and no active smoking status (68.3%) (**Table S1**). Chemical detection rates were at least 97.6% for PFOS, PFOA, PFHxS, and PFNA, and 79.8% and 51.9% for PFDA and PFUnDA, respectively (**Table S2**). Geometric mean (GM) concentrations among the NHANES participants reached 5.72 (PFOS), 2.04 (PFOA), 1.22 (PFHxS), 0.72 (PFNA), 0.20 (PFDA) and 0.13 (PFUnDA) ng/mL (**Figure 1B**), which correspond to 0.26-, 1.17-, 0.36-, 1.42-, 1.04- and 0.68-fold HBC in the reference European population. Therefore, exposure in the US general adult population falls between 0.3- and 1.4-fold HBC, the lower end of the concentration range we tested in the *in vitro* immunoassays. PFAS serum concentrations declined across cycles; for instance, GM concentrations of PFOS declined from 11.79 ng/mL in 2007-2008 to 3.51 ng/mL in 2017-2018, and were higher in men than in women (7.73 vs. 3.99 ng/mL for PFOS) (**Tables S1-S2**). All six PFAS were positively correlated, with Spearman coefficients between 0.18 and 0.75. The strongest correlated single chemicals were PFDA and PFUnDA, PFNA and PFDA, and PFNA and PFOA (**Figure 1C**).

In single-pollutant models, doubling concentrations of PFDA and PFUnDA were associated with a reduction in WBC counts by 1.7% (95% CI: −2.93, −0.52) and 2.5% (−3.61, −1.31), respectively. PFUnDA was also associated with 1.6% lower monocyte counts (−2.96, −0.20) (**Figure 1D**). In contrast, lymphocyte percentages increased with doubling concentrations of PFDA (1.9%, 0.67-3.07), PFUnDA (1.6%, 0.61-2.67), and PFOS (1.4%, 0.31-2.58). Effect estimates for PFOA, PFHxS, and PFNA had the same direction, but their CI included zero. Changes in PFAS concentrations were not associated with lymphocyte counts or monocyte percentages. In the mixture analysis, a one-quartile increase in all six PFAS was associated with 2.4% lower WBC counts (−4.46, −0.37; *p*=0.0216) (**Figure 1D**). The joint association with lymphocyte percentages was positive (2.0%) and of similar magnitude to the single-compound estimates, but only reached statistical significance in the PSU-level bootstrap sensitivity analysis (0.02 to 4.03; *p*=0.0483 vs. design-based model: −0.03 to 4.08; *p*=0.0529) (**Table S4**). PFUnDA (0.45), PFDA (0.31), and PFOS (0.23) had negative weights, driving the joint association with WBC counts. Whereas PFOS (0.47) and PFDA (0.44) showed the largest positive weights for the joint association with lymphocyte percentages (**Figure 1E**).

### The PFAS mixture has minor effects on immune cell composition at steady state

To examine whether these population-level associations may be reproduced on peripheral immune cells, we treated resting PBMCs with the MIX for 24 h (**Figure 1F**, **Figure 2A**) and immunophenotyped them using CyTOF. Following chemical exposure at concentrations ranging from general-population to environmental point-source levels (1-fold to 1000-fold HBC), T lymphocyte frequencies were slightly higher than in DMSO controls but did not differ significantly, and monocyte frequencies were unchanged (**Figure 1F**). HDC clustering of CyTOF data resolved 22 metaclusters (**Figure 2B, 2D**), of which 14 corresponded to pure immune populations including T, B, NK, monocyte, and DC subsets (**Tables S8-S10**). The composition of the PBMC pool was preserved across the three tested PFAS concentrations (**Figure 2C**). None of the 14 annotated metaclusters differed significantly between the MIX at 1000-fold HBC and DMSO (all *p*>0.05; **Figure 2E**). Conversely, the MIX at 1000-fold HBC increased the mean expression of the activation marker CD38 on CD4 Tcm (*p*=0.0481) and γδT cells CD127+ (*p*=0.0405) relative to DMSO, whereas no significant effect was observed in CD8 Temra and MAIT/NKT T cells (**Figure 2F**). Manual gating partially validated these results and resolved the unassigned populations from the clustering. Viability and frequencies of NK, MAIT/NKT, monocyte, and DC main cell populations and subsets were similar to DMSO for all tested concentrations of the MIX (**Figure S3**). Frequencies of Tcm CD4 cells showed a slight increase (*p*=0.0021; **Figure S3B**) at 100-fold HBC, and the ratio of naive CD27− to memory CD27+ B cells was reduced (*p*=0.0455) without changes in plasmablasts at 1000-fold HBC (**Figure 2G**, **Figure S3D**).

**Figure 2.**
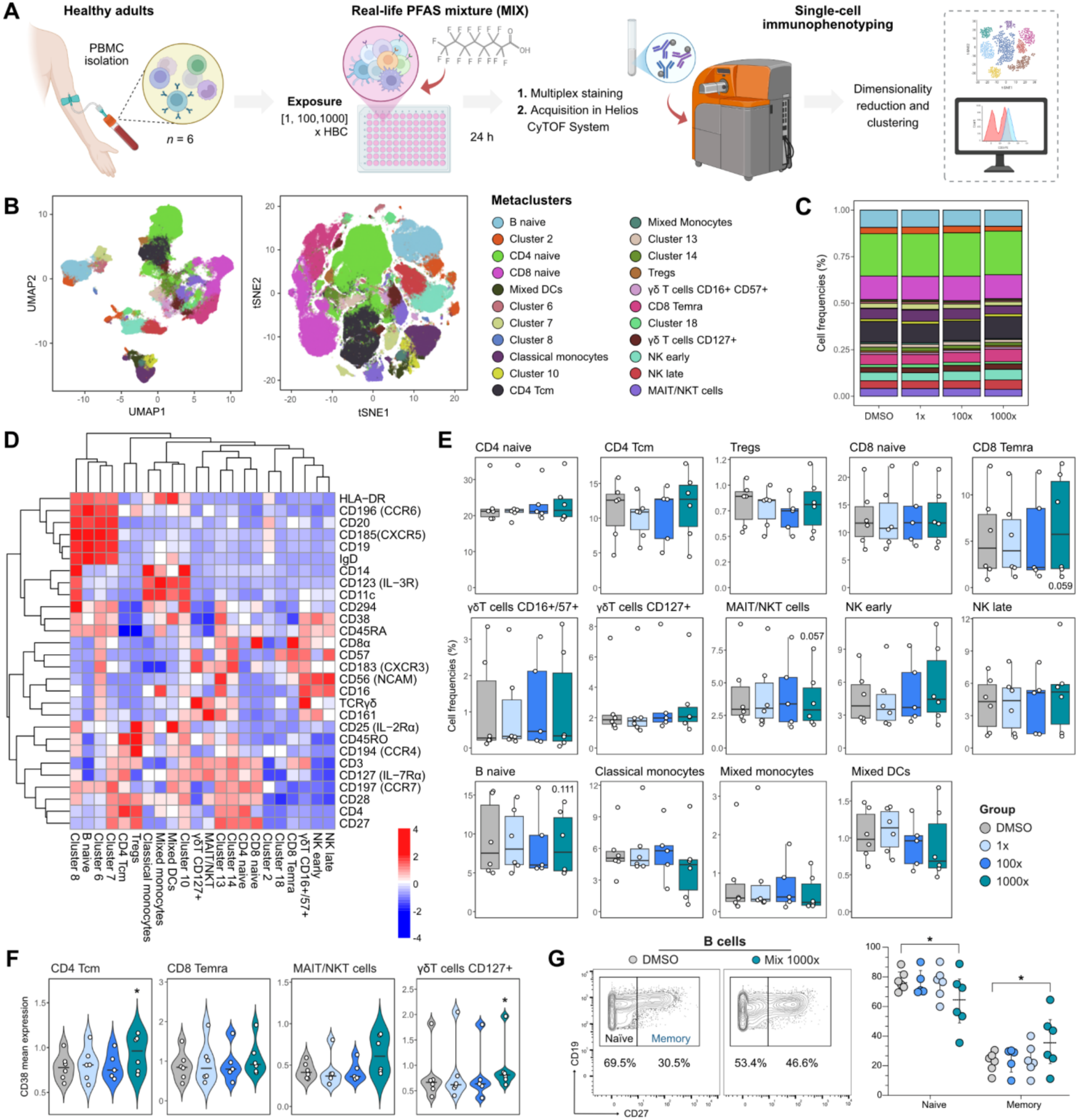
Single-cell immunophenotyping of resting PBMCs exposed to a real-life PFAS mixture. (**A**) PBMCs (n = 6) were exposed to the PFAS mixture (MIX) at 1-, 100-, or 1000-fold HBC or to 0.1% DMSO for 24 h, stained with a 30-marker panel and acquired on a Helios mass cytometer. (**B**) UMAP and t-SNE visualization of the 22 metaclusters identified by FlowSOM. (**C**) Relative frequencies of the metaclusters per exposure group. (**D**) Heatmap of the scaled median expression of each marker across metaclusters, with hierarchical clustering of markers and metaclusters. (**E**) Frequencies of the 14 annotated metaclusters, expressed as a percentage of pure-population events. Unassigned metaclusters were excluded. (**F**) Mean CD38 expression in CD4 Tcm, CD8 Temra, MAIT/NKT cells, and γδT cells CD127+. (**G**) Representative plots and frequencies of naive (CD27−) and memory (CD27+) B cells obtained by manual gating. All comparisons with DMSO were tested by paired ANOVA followed by Dunnett’s test. \**p* < 0.05.

### The PFAS MIX reduces the TCR-dependent activation of CD4 T cells

Given that the PFAS MIX at 1000-fold HBC selectively modified CD38 mean expression and memory phenotypes of Th cells within the PBMC pool, we isolated CD4 T cells and exposed them to the PFAS MIX and individual compounds. CD4 T cell monocultures (purity above 95%) facilitated the characterization of direct PFAS immunomodulation, as antigen-specific responses and indirect modulation via DCs or monocytes are negligible in an accessory cell-free system (**Figure 3A**). The activation control panel showed that CD4 T cells from all donors responded to TCR stimulation; PHA increased the mean frequency of CD69+ CD25+ cells and CD40L cells to 74.5% and 19.9% (*p*<0.001) relative to cells cultured with medium alone (1.2% and 0.6%), respectively. PHA also reduced the mean cell viability from 91.7% to 74.0% (*p*=0.0006; **Figure S8**). The joint clustering of all 154 samples resolved 17 CD4 T cell metaclusters, comprising naive, activated naive, and Temra cells, three Treg subsets, and Tfh-, Th1-, Th1/Th2-, Th1/Th17-, Th2-, and Th22-like cells with central or effector memory phenotypes. Nine of these subsets expressing CD69 or CD25 were defined as activated (**Figure 3B-D**; **Tables S11-S13**). The metaclusters were consistent across PFAS exposures, showing preserved marker expression and a similar relative distribution (**Figures S4-S5**; **Figure 3C**). At environmental point-source concentrations (1000-fold HBC), the MIX reduced the frequency of total activated CD4 T cells (*p*=0.0008), activated naive cells (*p*=0.0002), Tfh-like Tcm CCR6+ cells (*p*=0.0060), and Th1-like Tem cells (*p*=0.0065) (**Figure 3E**). PFOS reproduced the two broadest effects, reducing total activated CD4 T cells (*p*<0.0001) and activated naive cells (*p*=0.0087), whereas no PFAS treatment modified the activation profiles of Th1/Th17-like Tem cells. At general-population and above the upper range of human exposure (1-fold and 100-fold HBC), the PFAS effect remained confined to the naive compartment, suggesting that antigen-inexperienced cells may be more susceptible to chemical-driven modulation. For instance, the MIX reduced activated naive CD69+ CD25+ cells at 1-fold (*p*=0.0096) and 100-fold HBC (*p*=0.0173), and PFDA had the same effect at 100-fold HBC (*p*=0.0418). Notably, PFOA, PFNA, PFUnDA, and PFHxS produced no significant changes in the activated metaclusters at any tested concentration (**Figure S6**).

**Figure 3.**
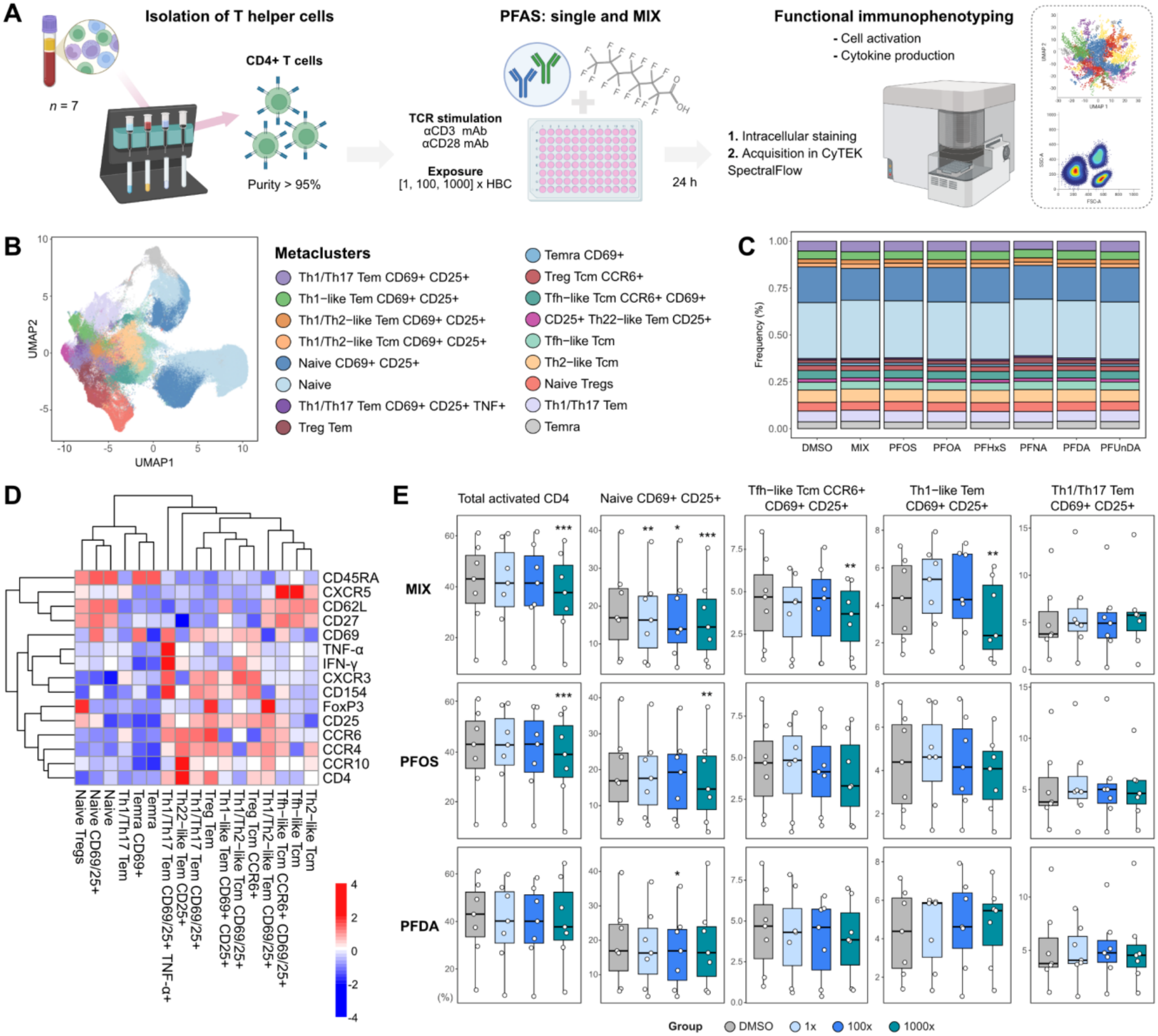
The PFAS MIX modulates TCR-dependent activation of CD4 T cells. (**A**) Isolated CD4 T cells (n = 7) were stimulated (anti-CD3 and anti-CD28 antibodies), exposed to the PFAS mixture (MIX) or the single PFAS at 1-, 100-, or 1000-fold HBC, or to 0.1% DMSO for 24 h, and analyzed using spectral flow cytometry. (**B**) UMAP visualization of the 17 CD4 T cell metaclusters identified by joint FlowSOM clustering of all 154 samples. (**C**) Relative frequencies of the metaclusters per compound. (**D**) Heatmap of the scaled median expression of each marker across metaclusters. (**E**) Frequencies of total activated CD4 T cells, defined as the sum of the nine non-T regulatory metaclusters expressing CD69 and/or CD25, and four activated metaclusters with more than 50 cells for individual testing, which were exposed to MIX, PFOS, or PFDA. Boxes show the median and interquartile range, and points represent individual donors. Each concentration was compared with DMSO using a paired ANOVA followed by Dunnett’s test. \**p* < 0.05, \*\**p* < 0.01, \*\*\**p* < 0.001.

### Single PFAS and their MIX induce a non-monotonic TNF-α response

We then manually gated the conventionally defined CD4 subsets to validate the clustering results (**Figure 4A**, **Figure S7**). Cell composition remained rather stable across the main CD4 subsets. The MIX at 1000-fold HBC reduced the total naive compartment (*p*=0.0391) while increasing the total memory (*p*=0.0467) and Tem (*p*=0.0218) cells; the effect on Tem was also observed at the lowest tested concentration (1-fold HBC, *p*=0.0176) (**Figure S9**). Among Th subsets, frequencies of Th22-like cells increased when exposed to the MIX (*p*=0.0018) and PFOS (*p*=0.0249) at 1000-fold. PFOS and PFHxS induced the expansion of Th2-like cells at 1-fold (*p*=0.0341 and *p*=0.0048) and 100-fold HBC (*p*=0.0210 and *p*=0.0004), and Treg cells at 1-fold and 100-fold HBC (*p*=0.0446 and *p*=0.0032), respectively (**Figure S10**). Furthermore, Th cell activation changes were consistent with the clustering patterns. At 1000-fold HBC, the MIX reduced CD69+ CD25+ cells within total CD4 T cells (*p*=0.0002), naive (*p*=0.0006), Tcm (*p*=0.0008), and Tem (*p*=0.0001) subsets (**Figure 4B**). PFOS again reproduced the effect in total CD4 (*p*=0.0012) and naive cells (*p*=0.0004). Furthermore, the MIX at 1000-fold HBC reduced activated Tfh-like (*p*=0.0003), Th1-like (*p*=0.0005) and Th2-like cells (*p*=0.0256), whereas PFOS also reduced activated Tfh-like cells at 1000-fold HBC (*p*=0.0262) and increased activated Th17-like cells at 100-fold HBC (*p*=0.0287) (**Figure 4C**). The remaining compounds produced only scattered changes, mostly in Temra cells. For instance, PFHxS increased activated Temra cells at 1-fold (*p*=0.0343) and PFDA at 100-fold HBC (*p*=0.0410) (**Figure S11**). PFHxS also increased activated Th1- and Th2-like cells at 100-fold (*p*=0.0213 and *p*=0.0355), and PFOA activated Th17-like cells at 1-fold (*p*=0.0420) (**Figure S12**). Neither the MIX nor PFOS altered CD40L expression, which increased only on Temra cells after PFHxS, PFDA, and PFUnDA exposures across the three tested concentrations (all *p*< 0.05; **Figure S13**).

**Figure 4.**
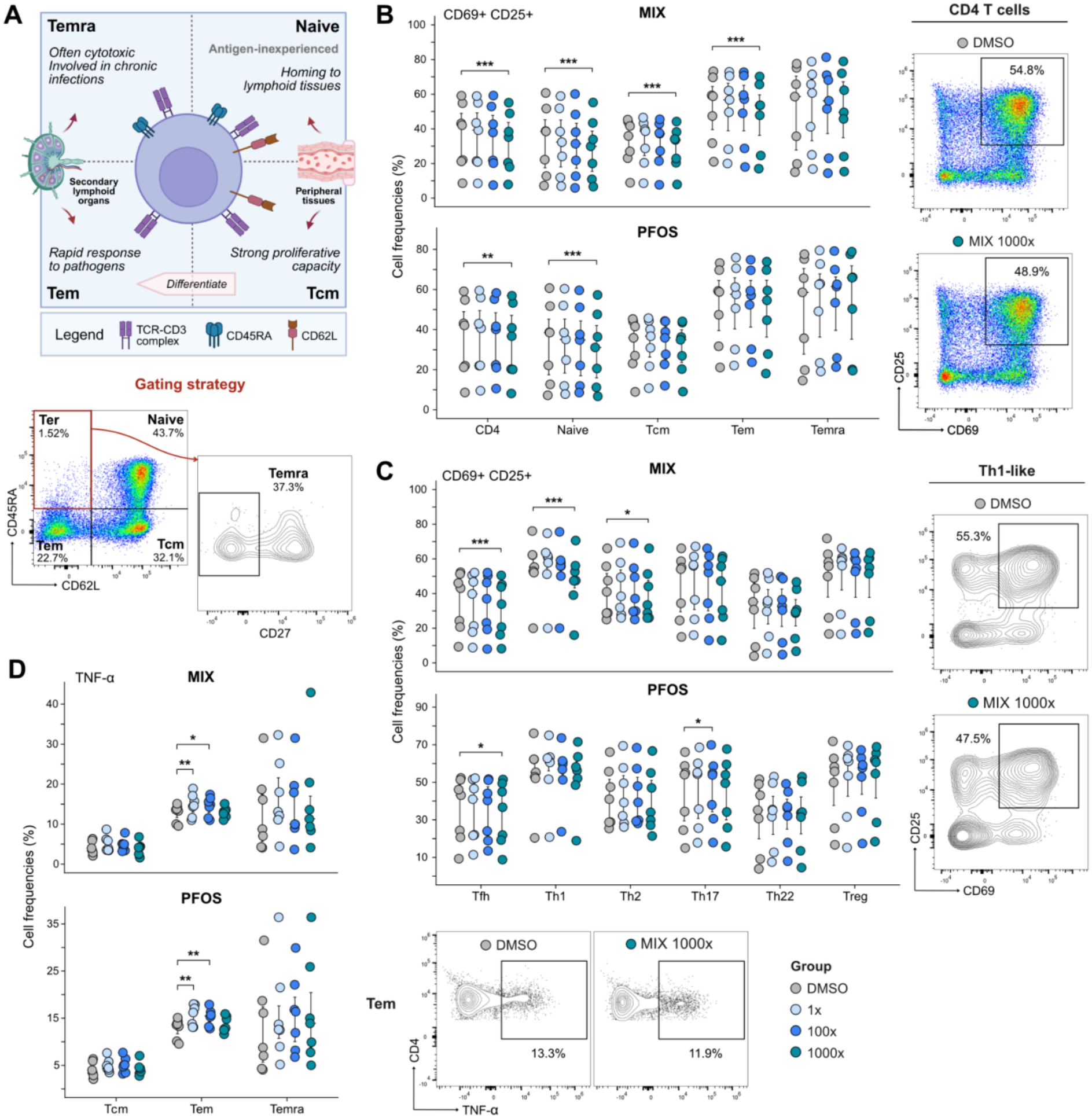
Effects of the PFAS MIX and PFOS on activation and effector function of CD4 T cell subsets. (**A**) Schematic representation of CD4 T cell differentiation from naive (CD45RA+ CD62L+) to central memory (Tcm, CD45RA- CD62L+), effector memory (Tem, CD45RA- CD62L-) and terminally differentiated effector memory (Temra, CD45RA+ CD62L- CD27-) cells. (**B**) Frequencies of CD69+ CD25+ cells within total CD4 T cells and within the naive, Tcm, Tem, and Temra subsets after exposure to the mixture (MIX) or PFOS at 1-, 100-, or 1000-fold HBC. Representative plots show CD69 and CD25 expression in CD4 T cells exposed to DMSO or to MIX at 1000-fold HBC. (**C**) Frequencies of CD69+ CD25+ cells within Tfh-, Th1-, Th2-, Th17- and Th22-like cells and Tregs. Representative plots show CD69 and CD25 expression in Th1-like cells exposed to DMSO or to MIX at 1000-fold HBC. (**D**) Frequencies of TNF-α+ cells within the Tcm, Tem, and Temra subsets. Representative plots show TNF-α expression in Tem cells exposed to DMSO or to MIX at 1000-fold HBC. Each concentration was compared with DMSO using paired ANOVA followed by Dunnett’s test. \**p* < 0.05, \*\**p* < 0.01, \*\*\**p* < 0.001.

On the other hand, intracellular cytokine production showed a non-monotonic trend in response to PFAS concentrations found in general populations and 100-fold higher. TNF-α+ Tem cells increased with the MIX at 1-fold (*p*=0.0062) and at 100-fold HBC (*p*=0.0224) but not at 1000-fold HBC; PFOS reproduced this response (*p*=0.0015 and *p*=0.0042; **Figure 4D**). We observed the same pattern for single PFAS compounds: at 1-fold HBC, TNF-α+ Tem cells increased after exposure to PFDA, PFUnDA, PFNA, PFOA, and PFHxS (*p* < 0.0001 to 0.0332) and TNF-α+ Temra cells following exposure to PFHxS, PFDA, PFNA, and PFOA (*p*=0.0100 to 0.0212). IFN-γ production remained almost unaffected, increasing only in Tem exposed to PFOA at 100-fold HBC (*p*=0.0365) (**Figure S14**).

### The mixture effect has a smaller magnitude than the sum of its components

In line with the effect addition hypothesis, we asked whether the immunomodulation of CD4 T cell activation by the MIX was equivalent to the sum of its individual-component effects. At 1-, 100-, and 1000-fold HBC, the measured mixture effect on CD4 T cell activation was smaller than expected under effect addition by 4.04, 7.09, and 3.73 percentage points, respectively; yet this difference only reached statistical significance (*p*=0.006) at 100-fold HBC. Therefore, our data suggest that the MIX modulates CD4 T cell activation to a lesser extent than predicted from the individual components (**Figure S15**).

### PFUnDA reduces IFN-γ, TNF-β, and IgG4 secretion by enriched B cells

Lastly, as the PFAS MIX modified the ratio of naive to memory B cells within the PBMC pool at steady state, we exposed enriched B cells (purity of 60-80%) to the MIX or its individual components at three additional concentrations: 0.5-fold, 10-fold, and 500-fold HBC (**Figure 5A**). Neither chemical treatment affected cell viability or proliferation in comparison with DMSO: most enriched B cells expressed Ki-67 (92-98%) and remained viable (81-96%) following 8 days of culture (**Figure S16**). In contrast, single PFAS selectively modulated enriched B cell protein secretion, which was presented as percentages relative to the donor-matched DMSO control. PFUnDA, the PFAS with the lowest abundance in the MIX, reduced the secretion of IFN-γ (−63%; *p*=0.0134), TNF-β (−47%; *p*=0.0266), and IgG4 (−38%; *p*=0.0215) at 1-fold HBC, as well as TNF-β at 10-fold HBC (−45%; *p*=0.0343). PFDA at 500-fold HBC also reduced TNF-β (−45%; *p*=0.028). Changes in IL-2 (−30%), soluble CD40L (−26%), and IgG4 (+73%) did not reach statistical significance (*p*=0.063-0.089). Some additional isolated differences in protein secretion were observed: PFOA increased IL-12p70 at 0.5-fold HBC (+120%; *p*=0.0363), and PFHxS increased IgD at 10-fold HBC (+52%; *p*=0.0165). The MIX did not significantly alter survival factors, cytokines, or immunoglobulins, although IgA and IgD were higher than in controls (+109% and +69%; *p*=0.060 and *p*=0.079) (**Figure 5B**).

**Figure 5.**
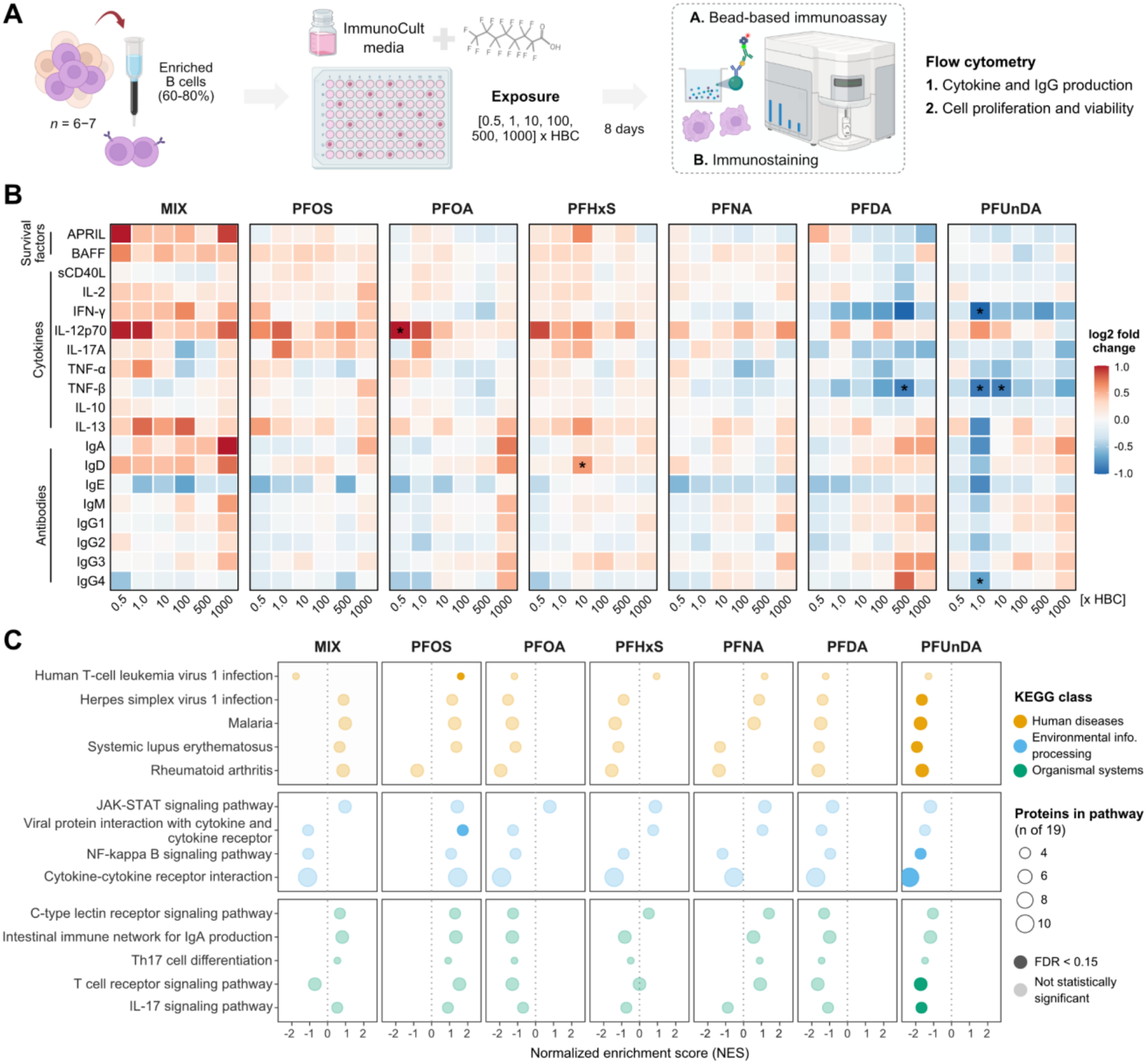
Long-chain PFAS modulate B cell secretion without affecting viability or proliferation. (**A**) Enriched B cells (n = 6-7) were cultured for eight days in ImmunoCult medium and continuously exposed to each single PFAS and the MIX at 0.5-, 1-, 10-, 100-, 500-, or 1000-fold HBC, or 0.1% DMSO. Proteins secreted in culture supernatants were quantified by bead-based immunoassays, and viability and proliferation were assessed by flow cytometry. (**B**) Heatmap of the log2 fold change of secreted survival factors, cytokines, and immunoglobulins (Ig) relative to DMSO, estimated from paired ANOVA. \**p* < 0.05. (**C**) Pre-ranked gene set enrichment analysis of the secreted proteins against the KEGG database at 1000-fold HBC, restricted to the 19 measured proteins. The five pathways with the lowest false discovery rate (FDR) in each KEGG class are shown and colored by class. Point size indicates the number of measured proteins in the pathway. Dark-colored points denote FDR < 0.15 (Benjamini-Hochberg within compound). NES: normalized enrichment score.

An exploratory pathway enrichment analysis was conducted with the protein ranks from the PFAS exposure at 1000-fold HBC, since the secretory response exhibited the highest divergence (up- and down-regulation) at this concentration. The strongest signal was the negative enrichment of cytokine-cytokine receptor interaction in response to PFUnDA (normalized enrichment score, NES=-2.32; FDR=0.0149), covering 11 of the 19 measured proteins. This PFAS treatment also showed negative enrichment of T cell receptor signaling (NES=−1.71; FDR=0.132), NF-κB signaling (NES=−1.71; FDR=0.132), and IL-17 signaling (NES=−1.66; FDR=0.136). Further enriched terms included two autoimmune disease pathways, systemic lupus erythematosus (NES=-1.91; FDR=0.127) and rheumatoid arthritis (NES=-1.63; FDR=0.145), with TNF-α and IFN-γ recurring among the leading-edge genes. Conversely, PFOS response involved positive enrichment of viral protein interaction with cytokine and cytokine receptor (NES=1.73; FDR=0.0370), driven by IL-2, TNF-β, and IL-10 genes (**Figure 5C; Table S15**).

## Discussion

In the present study, we characterized the immunomodulatory effects of six legacy PFAS and their MIX on human PBMCs and enriched lymphocytes at exposure scales aligned with epidemiological studies. In NHANES adults, a one-quartile increase in the PFAS mixture was linked to lower WBC counts, with PFOS, PFDA, and PFUnDA being the main contributors to the joint effect. PFDA and PFUnDA were also associated with increased frequencies in lymphocyte percentages. *In vitro*, while the MIX effect on cell composition was restricted to CD4 Tcm and B cells within resting PBMCs, it reduced activated naive CD4 T cells at general-population concentrations and activated Th subsets at environmental point-source ranges. The latter effects were mainly attributable to PFOS, the most abundant compound within the MIX. In contrast, PFUnDA suppressed enriched B cell secretion of cytokines and antibodies, such as IFN-γ, TNF-β, and IgG4, at general-population exposure levels. Overall, our findings identify *in vitro* lymphocyte activation and secretory function in response to antigen-independent stimulation as sensitive targets of PFAS MIX acute effects.

Mapping our immune endpoint findings onto the HBC exposure scale revealed distinct PFAS concentration-dependent responses. NHANES serum concentrations ranged between 0.3- and 1.4-fold HBC and were comparable to those measured in the Scandinavian reference population (24). Exposure to legacy PFAS remains a public health concern, as all six compounds are continuously detected across child and adult populations in Norway and Sweden (43–45). At 1-fold HBC, the MIX and all single PFAS increased TNF-α-producing Tem cells, while the MIX reduced activated naive CD4 T cells. A broad suppression of activated CD4 T cell memory subsets was mostly observed at 1000-fold HBC, a concentration above the upper 95^th^ percentile of occupational exposure (46, 47).

Firstly, our findings showed that PFAS-specific effects differed markedly between immune endpoints. At 1000-fold HBC, PFOS reproduced the broadest MIX effects on T cell activation, reducing CD69+ CD25+ cells within the total and naive CD4 T compartments. Notably, the MIX also reduced activated naive CD4 T cells at 1-fold HBC, suggesting that this compartment is particularly sensitive to PFAS immunotoxicity. Accordingly, we previously reported that another six-component PFAS mixture at human-relevant concentrations (0.02, 0.2, or 2 ng/mL) diminished the activation of CD4, CD8, NKT, and MAIT cells within the PBMC pool following anti-CD3/CD28 stimulation (9). Although the stimulation protocol differed, these independent results support polyclonal T cell activation as a sensitive endpoint for the assessment of PFAS mixture effects. On the other hand, enriched B cell functionality was disrupted by PFUnDA and PFDA, the least abundant long-chain carboxylates from the tested MIX. PFUnDA reduced IFN-γ, TNF-β, and IgG4 secretion at 1-fold HBC, whereas PFDA reduced TNF-β at 500-fold HBC. Among 15 PFAS tested in human Namalwa B and Jurkat T lymphoma cell lines, PFDA was the most potent inhibitor of IL-2, while both PFDA and PFNA also reduced RAG1 and RAG2 expression in Namalwa cells (48, 49). Therefore, these PFAS may not only impair gene recombination processes involved in maintaining antibody diversity, but also interfere with T cell-dependent antibody responses.

Notably, PFDA, PFUnDA, and PFOS were consistently correlated with changes in circulating leukocytes in the analyzed sample of NHANES participants. For instance, doubling concentrations of PFDA and PFUnDA in serum were associated with a reduction in WBC counts, and together with PFOS, were also associated with higher lymphocyte percentages. Studies in the US population have described similar changes in WBCs in relation to other PFAS compounds. In 42,782 adults from the Mid-Ohio Valley cohort (2005–2006), serum concentrations of PFHxS, PFOA, and PFOS were associated with higher total lymphocyte counts and percentages (1.12%-7.33% and 0.36-1.77 increase per interquartile range) but not CD4 T cells (50). Nonetheless, changes in PBMC composition were not reproducible *in vitro,* possibly due to the short exposure duration. Cell composition in culture systems can change only through differential death (not observed at any tested concentration) or proliferation, which cannot be assessed within 24 h because human lymphocytes require more time to complete their first division (51). Yet Ki67 expression was comparable between PFAS and DMSO treatments among enriched B cells after eight days, providing no evidence of altered proliferation under these experimental conditions. The discrepancy between the epidemiological and *in vitro* findings may reflect systemic responses to chronic exposure that were not captured by the experimental model. This aligns with an *in vivo* study showing that oral PFOS exposure for 28 days at 0.1-5 mg/kg total administered dose (TAD) did not alter splenic B and T cell populations in female B6C3F1 mice (52).

Our experimental design characterizes how PFAS modulate antigen-independent T cell immune responses following polyclonal TCR-dependent stimulation. Thus, reported changes in CD69, CD25, and CD40L expression and TNF-α production reflect CD4 T cell responsiveness to activation signals involving Ca^2+^/NFAT, MAPK/AP-1, and NF-κB downstream pathways (53). In contrast to PHA, which non-specifically cross-links glycosylated surface proteins, anti-CD3/CD28 stimulation provides a more physiological mode of T cell activation by binding specific molecular targets within the TCR/CD3 complex. PHA not only upregulated surface activation markers but also reduced T cell viability; this is an expected consequence of the supra-physiological polyclonal stimulation driving activation-induced cell death (54), which is mediated by TRAIL/DR5 and Fas signaling in primary human CD69+ CD4 T cells (55). Moreover, by isolating CD4 T cells to above 95% purity, we have demonstrated that PFAS modulation of TCR-dependent activation is independent of APCs. Nevertheless, CD4 T cell phenotypic and functional changes following PFAS exposure, including CD40L expression and Th programming, do not provide evidence of a potential impairment of antigen-independent antibody production. Neither the MIX nor PFOS altered CD40L expression, a molecule that provides a contact-dependent signal through which activated CD4 T cells regulate humoral immunity (56). Conversely, PFHxS, PFDA, and PFUnDA produced non-monotonic changes in the frequency of CD40L+ Temra cells across concentrations ranging from 1- to 1000-fold HBC, without affecting CD69 or CD25 expression. As we reported in PBMC responses to SARS-CoV-2 spike peptide (26), the MIX at 1000-fold HBC reduced activated Tfh-like cells, a circulating subpopulation that supports B cell selection and differentiation via CD40L, IL-21, and IL-4 stimulation (57). Yet, here we also demonstrated that the MIX modulatory effect is driven mostly by PFOS and independent of antigen-specificity and APC engagement. At human-relevant exposure concentrations (1- and 100-fold HBC), PFHxS and PFOS increased Th2-like cell frequencies and activated Th1-, Th2-, and Th17-like cells, suggesting endpoint- and concentration-specific changes in activation and chemokine receptor expression rather than a clear disruption of Th polarization. In line with these findings, the Norwegian EuroMix adult cohort reported that serum PFHxS was positively associated with Tem cells bearing a Th2 chemokine receptor profile (CCR4+ CXCR3-), and PFOS was positively associated with Th2/Th17-skewed Tem cells and increased CD25+ memory CD4 T subsets (58).

The second cellular model complements this approach by assessing cytokine and IgG secretion in B cell enriched cultures stimulated with a commercial cytokine cocktail. In these experimental conditions, the MIX or its single PFAS compounds did not exhibit general cytotoxic effects. PFUnDA reduced the secretion of IFN-γ, TNF-β, and IgG4 at 1-fold HBC, and PFHxS increased IgD secretion at 10-fold HBC. TNF-β, also known as lymphotoxin-α, plays a critical role in maintaining follicular DC networks and germinal center microarchitecture required for effective IgG class-switching (59). Therefore, a PFUnDA-induced concomitant reduction of TNF-β and IgG4, an isotype whose production is dependent on CD40 engagement and type 2 cytokines, may be suggestive of impaired class switching (60). Other studies have reported similar functional changes in the B cell compartment in response to PFAS at general population and occupational exposure concentrations. For instance, PFOA at 20-100 ng/mL reduced the naive-to-memory B cell ratio and IgG secretion (61), whereas transcriptomics analysis of PBMCs from European adults revealed perturbation of B cell receptor signaling and germinal center and plasma cell development networks (62). In line with our findings in CD4 T cells, *ex vivo* IL-4, IL-5, and IL-6 production by anti-CD3-stimulated CD4+ T cells was unaffected in female B6C3F1 mice orally exposed to PFOS for 28 days (0.1–1 mg/kg TAD), whereas anti-CD40-stimulated B cells from the same mice produced approximately six-fold more IL-6 than controls (52). Together, these observations demonstrate that PFAS can selectively modify lymphocyte secretory responses across distinct cell subsets. Recent work reported that 24 h exposure to PFOA, PFOS, PFNA, or PFHxS at 0.00126, 0.126, or 12.6 µg/mL reduced IgG and IgM secretion after five days of stimulation with the TLR9 agonist ODN2006 and IL-2 (19). Although this PBMC-based model differs from an enriched B cell system by cell composition, it validates PFAS capacity to modulate IgG production independent of cognate antigen recognition. It should be noted, however, that our enriched B cell cultures (60-80% purity) contained residual T and NK cells that are also major sources of IFN-γ and TNF-β (59); thus, the observed inhibition of cytokine responses may reflect combined PFAS effects on both B cells and residual T or NK cells.

The effects of the PFAS MIX on T cell activation were not consistently additive. For total activated CD4 T cells, the measured MIX effect was smaller than the summed single-compound effects at all three tested concentrations, reaching a statistically significant difference of 7.09 percentage points at 100-fold HBC. Thus, our findings provide evidence of potential sub-additive effects for this endpoint at the upper range of human exposure. Nonetheless, because our analysis is limited by the sample size, we could not establish whether other immune endpoints follow the same interaction pattern. In experimental studies, PFAS mixtures may produce non-monotonic and non-additive immunotoxic effects across mixture compositions and immune endpoints. In female C57BL/6 mice infected with influenza A virus, subacute exposure to PFOS and PFOA (1.88 mg/kg/day) reduced specific T cell subsets, such as CD8 and Treg cells, and early virus-specific IgM production. A more complex mixture including these two PFAS plus PFHxS and PFNA (0.376 and 0.26 mg/kg/day) diminished lymph node and germinal center B cells while exacerbating infection-induced weight loss (63). In contrast, while PFOS at 100 µg/mL suppressed anti-CD3-induced IL-2 secretion, PFOA (0.005 to 10 µg/mL) alone or mixed with PFOS did not affect IL-2 production by primary CD4 T cells, indicating that PFOA attenuated PFOS-induced T cell modulation (64). Moreover, comparing the effects of single PFAS and their mixtures in primary human liver spheroids demonstrated that transcriptomic points of departure followed the predicted concentration addition response (65); whereas in multiple human cell types potency was underestimated under concentration addition predictions (66). Collectively, these experimental findings suggest that PFAS may exhibit synergistic and antagonistic interactions within mixtures.

A major strength of our study is the integration of population-based exposure data with human *in vitro* assays using a common exposure scale. The parallel assessment of the six individual PFAS and their mixture, together with high-dimensional cytometry and functional secretory endpoints, allowed us to distinguish compound-specific effects across complementary *in vitro* models. Nevertheless, several limitations should be acknowledged. First, as PFAS intracellular concentrations and chemical-free fractions were not quantified in culture media, findings are not entirely comparable between the CD4 T and enriched B cell culture systems. Second, PFAS exposures were limited to a relatively small number of donors (n = 6-7), which restricted statistical power and prevented sex-stratified analyses. Enriched B cell cultures contained a considerable proportion of other lymphocytes (20-40%), hindering the characterization of PFAS effects resulting from direct B cell modulation and T-B cell interactions. Third, NHANES analyses were cross-sectional and cannot establish temporal causality; however, the risk of reverse causality is low because legacy PFAS can bioaccumulate for years (67) while circulating leukocytes undergo a faster turnover with half-lives of days to months (68). Lastly, our *in vitro* analyses were exploratory, with no adjustment for multiple testing across all endpoints and treatment comparisons; thus, confirmatory studies in larger, independent donor panels are warranted.

## Conclusions

Altogether, our findings demonstrate that six legacy PFAS and their mixture modulate distinct functional components of adaptive immunity, without altering lymphocyte viability. The MIX and PFUnDA selectively suppressed CD4 T cell activation and antigen-independent secretory capacity in enriched B cell cultures, respectively. PFUnDA was also associated with lower WBC counts and increased lymphocyte percentages in US NHANES participants. The MIX immunomodulatory effects were recapitulated by exposure to PFOS alone at high concentrations and were smaller in magnitude than the summed effects of its components for the CD4 T cell activation endpoint. This evidence shows that PFAS immunotoxicity is compound- and endpoint-specific, with differential effects at general-population and environmental point-source concentrations. By integrating epidemiological data with antigen-independent human-cell bioassays, our study supports investigating PFAS immunomodulation across relevant exposure ranges and assessing chemical mixtures alongside individual compounds.

## CRediT authorship contribution statement

**Sergio Gómez-Olarte:** Writing – review & editing, Writing – original draft, Visualization, Methodology, Investigation, Formal analysis, Conceptualization. **Allison C. Spring:** Writing – review & editing, Methodology. **Arkadiusz Pierzchalski:** Writing – review & editing, Methodology. **Julia Howanski:** Methodology. **Nicole Meyer:** Writing – review & editing, Methodology, Supervision, Conceptualization**. Ana C. Zenclussen:** Writing – review & editing, Project administration, Funding acquisition, Conceptualization. **Anne Schumacher:** Writing – review & editing, Supervision, Conceptualization.

## Acknowledgments

The ENDOMIX project has received funding from the European Union’s European Health and Digital Executive Agency under grant agreement No. 101136566. Views and opinions expressed are however those of the author(s) only and do not necessarily reflect those of the European Union or the European Health and Digital Executive Agency. Neither the European Union nor the granting authority can be held responsible for them. We thank all blood donors for their engagement in the project. We thank all blood donors for their contribution to the study and Oddvar Myhre from the Norwegian Institute of Public Health for providing the tested PFAS compounds and valuable feedback on the manuscript draft. Illustration elements in the figures were created using BioRender.com.

## Data availability

NHANES data are publicly available from the National Center for Health Statistics. The flow cytometry data and analysis code are available upon request to the corresponding author.

